# Sequential PRC2 activities establish and maintain the H3K27me3 landscape during *Arabidopsis* embryogenesis

**DOI:** 10.64898/2026.11.27.769667

**Authors:** Maximillian A. Schwarze, Isabel Díez-Santos, Marc W. Schmid, Diana Zörner, Sara Simonini

**Affiliations:** Institute of Plant and Microbial Biology, University of Zurich, Zollikerstrasse 107, CH8008, Zurich, Switzerland; MWSchmid GmbH, 8750 Glarus, Switzerland

## Abstract

Plant embryogenesis requires extensive transcriptional reprogramming to establish the embryonic body plan and coordinate maturation. *Polycomb* Repressive Complex 2 (PRC2) regulates plant development through histone H3 lysine 27 trimethylation (H3K27me3), yet its dynamics during embryogenesis and the contributions of individual PRC2 catalytic subunits remain poorly understood. Here, we profiled H3K27me3 across successive stages of *Arabidopsis thaliana* embryogenesis and investigated the roles of the PRC2 subunits MEDEA (MEA) and CURLY LEAF (CLF). H3K27me3 was extensively established by the globular stage and dynamically remodelled during maturation, with maturation-associated genes losing the mark and earlier embryonic regulators gaining it. Loss of MEA caused widespread, stage-specific H3K27me3 depletion at developmental and hormone-signalling regulators, persisting to maturation in the rare *mea* embryos that escape abortion. Strikingly, despite its lower accumulation and shorter expression window compared with CLF and SWINGER (SWN), MEA was required for H3K27me3 at key regulators of the embryonic body plan, whereas loss of CLF affected far fewer loci, predominantly associated with defence responses. Our findings show that the functional specialization of PRC2 catalytic subunits extends to the embryonic chromatin landscape, in which the transiently expressed MEA has a disproportionate and lasting influence on the chromatin landscape of the developing embryo.

## INTRODUCTION

Embryogenesis requires the progressive establishment of distinct cell identities and developmental programmes. In flowering plants, it comprises two phases: morphogenesis, during which the body plan and tissue identities are established, and maturation, during which the embryo acquires the properties required for seed survival and germination (Capron et al., 2009; Leprince et al., 2017). In *Arabidopsis thaliana*, embryogenesis begins with the asymmetric division of the zygote, establishing apical-basal organization. Subsequent divisions generate the globular embryo, when major cell lineages are specified, followed by the heart stage, marked by cotyledon emergence. By the late heart stage, the embryonic body plan, including root and shoot meristems, is established (Fig. 1A; (Palovaara et al., 2016; ten Hove et al., 2015)). Maturation then involves growth, reserve accumulation, desiccation tolerance and dormancy, coordinated by the LAFL transcription factors LEAFY COTYLEDON 1 (LEC1), ABSCISIC ACID INSENSITIVE 3 (ABI3), FUSCA 3 (FUS3) and LEC2, together with abscisic acid signalling (Santos-Mendoza et al., 2008; Jia et al., 2014). These transitions require extensive transcriptional reprogramming (Hofmann et al., 2019; Belmonte et al., 2013), yet the contribution of chromatin regulation remains incompletely understood.

**Figure 1.**
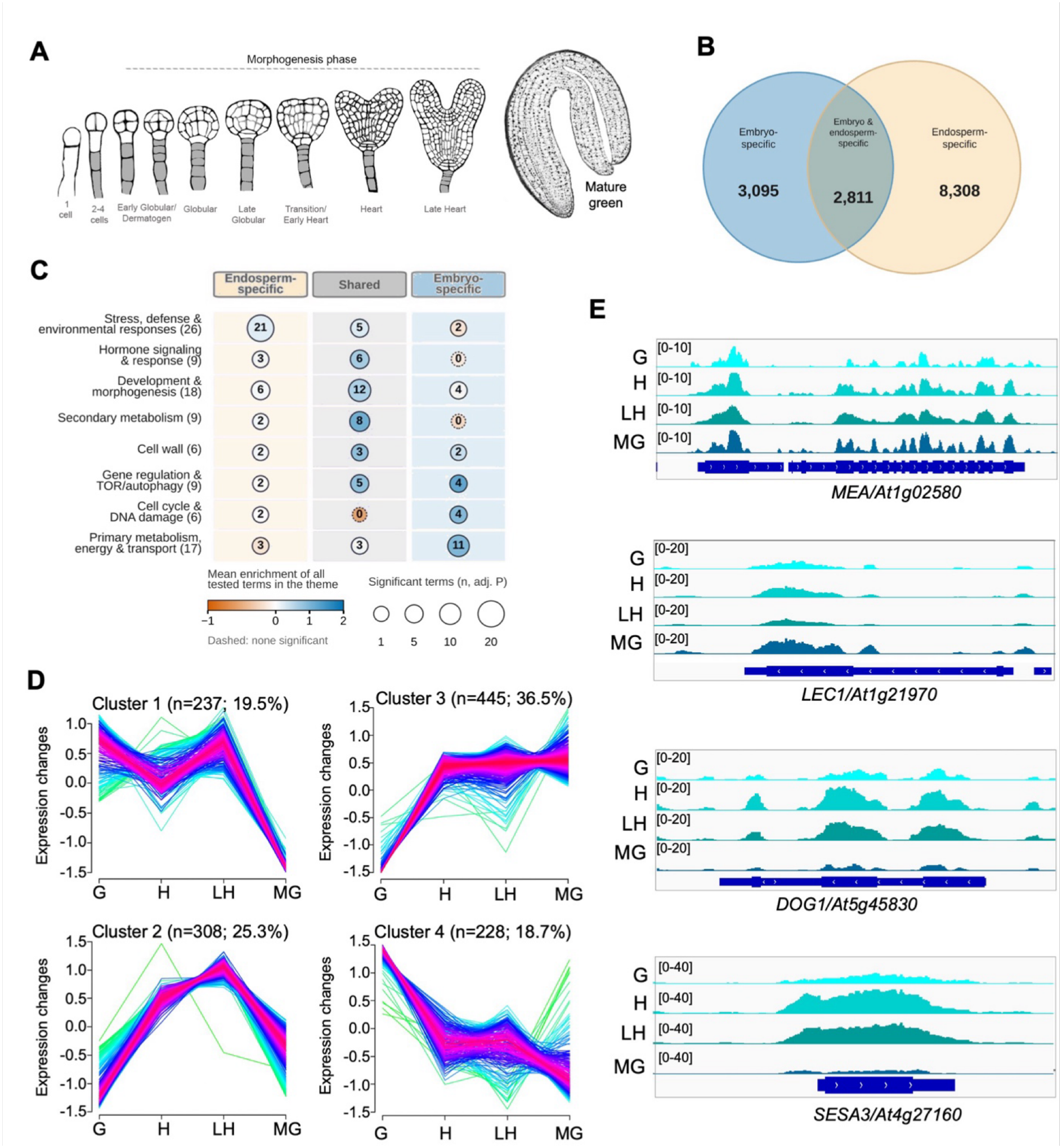
H3K27me3 is dynamically remodelled during *Arabidopsis* embryogenesis. **(A)** Embryonic stages profiled by CUT&Tag: globular (G), heart (H) and late heart (LH) during morphogenesis, and mature green (MG) during maturation. **(B)** Overlap between H3K27me3-marked regions in embryos (globular, heart and late heart stages combined) and 4 days after pollination endosperm (dataset from Del Toro-De León et al., 2024). **(C)** GO enrichment of embryo-specific, endosperm-specific and shared H3K27me3-marked genes, grouped into functional categories. Circle size and number, significantly enriched terms (number in brackets); colour, mean enrichment of all tested terms; dashed circles, no significant terms. **(D)** Clustering of H3K27me3 profiles across embryonic stages (z-score; n genes per cluster indicated). **(E)** H3K27me3 genome-browser tracks at *DOG1* (At5g45830), *SESA3* (At4g27160), *LEC1* (At1g21970) and *MEA* (At1g02580). Cluster membership is indicated; y-axis, normalized signal.

*Polycomb* Repressive Complex 2 (PRC2) catalyses histone H3 lysine 27 trimethylation (H3K27me3), a modification associated with transcriptional repression (Margueron and Reinberg, 2011). Essential for animal embryogenesis (O’Carroll et al., 2001; Pasini et al., 2004), PRC2 in *Arabidopsis* contains one of three catalytic subunits: MEDEA (MEA), CURLY LEAF (CLF) or SWINGER (SWN), with distinct but overlapping developmental functions (Goodrich et al., 1997; Grossniklaus et al., 1998; Chanvivattana et al., 2004; Mozgova and Hennig, 2015). MEA is a maternally expressed and imprinted gene essential for endosperm development (Grossniklaus et al., 1998; Kinoshita et al., 1999), but also functions in early embryogenesis (Grossniklaus et al., 1998; Vielle-Calzada et al., 1999; Raissig et al., 2013; Simonini et al., 2021). Embryos derived from *mea* egg cells exhibit patterning defects and developmental arrest, as MEA restricts cell proliferation by repressing core cell cycle genes (Grossniklaus et al., 1998; Simonini et al., 2021). Conversely, *clf swn* embryos develop largely normally, but seedlings fail to sustain vegetative development and form callus-like and somatic embryo-like structures (Chanvivattana et al., 2004). This reflects ectopic activation of LAFL genes and accumulation of seed storage compounds in vegetative tissues (Bouyer et al., 2011; Mozgová et al., 2017). Despite this genetic evidence, the contribution of PRC2 to embryonic chromatin regulation remains poorly understood. H3K27me3 landscapes have been extensively characterized in vegetative tissues (Zhang et al., 2007; Lafos et al., 2011), whereas systematic profiling across developmental stages in isolated Arabidopsis embryos is still lacking. Available datasets primarily derive from whole seeds (Scotton et al., 2026) or endosperm (Moreno-Romero et al., 2016; Del Toro-De León et al., 2024), leaving H3K27me3 dynamics from morphogenesis to maturation largely unexplored. Moreover, the contributions of individual PRC2 catalytic subunits to embryonic chromatin regulation remain unclear. Although MEA, CLF and SWN are co-expressed during seed development, genetic and functional studies indicate that they are not interchangeable (Chanvivattana et al., 2004; Wang et al., 2006; Spillane et al., 2007; Jeong et al., 2011). Whether this functional specificity is reflected in their contributions to the embryonic H3K27me3 landscape remains unknown.

Here, we profiled H3K27me3 in isolated *Arabidopsis* embryos during morphogenesis (globular, heart and late heart) and maturation (mature green), and compared these profiles with endosperm and whole seed data to identify shared and tissue-specific targets. H3K27me3 was largely established by the globular stage and remodelled during maturation, as dormancy and storage reserve genes lost the mark and early embryonic regulators, including *LEC1* and *MEA*, gained it. Although CLF and SWN are expressed at higher levels and for longer than MEA during embryogenesis, loss of CLF affected H3K27me3 at far fewer loci than loss of MEA, and embryonic body-plan regulators required MEA but not CLF for deposition. Together, our findings establish a stage-resolved resource for embryonic chromatin regulation and provide a molecular basis for the essential role of MEA during early *Arabidopsis* embryogenesis.

## RESULTS and DISCUSSION

### H3K27me3 undergoes dynamic changes during plant embryogenesis

To investigate H3K27me3 dynamics from morphogenesis to maturation, we profiled its genome-wide distribution by CUT&Tag in isolated embryos at the globular (G), heart (H) and late heart (LH) stages, spanning morphogenesis, and at the mature green stage (MG), representing the culmination of embryonic maturation (Fig. 1A; Table S1). We first compared regions marked at any embryonic stage with those marked in the endosperm (Del Toro-De León et al., 2024), and whole seed (Scotton et al., 2026), analysed using the same pipeline. This identified 3,095 embryo-specific regions, 8,308 endosperm-specific regions and 2,811 regions specifically marked in both tissues but not in whole seed (Fig. 1B, Fig. S1). Gene Ontology (GO) enrichment analysis of genes associated with these regions revealed distinct functional signatures (Fig. 1C). Genes marked in both tissues were enriched for developmental and morphogenetic processes, hormone signalling, secondary metabolism and gene regulation, suggesting that H3K27me3 represses common developmental programmes throughout the seed. Endosperm-specific genes were enriched for stress and environmental responses, whereas embryo-specific genes were associated with primary metabolism, energy production and transport, cell cycle and gene regulation. Thus, besides a shared developmental core, H3K27me3 is associated with tissue-specific functional programmes in the two products of double fertilization.

We next examined H3K27me3 dynamics during embryogenesis. Clustering embryo-marked regions by relative H3K27me3 enrichment identified four patterns (Fig. 1D; Table S2). Cluster 1 showed fluctuating enrichment during morphogenesis, peaking at the late heart stage (19.5% of the regions), whereas cluster 2 increased progressively from globular to late heart. Both clusters showed substantial reduction in H3K27me3 at the mature green stage. Cluster 4 showed the highest enrichment at the globular stage, followed by a marked reduction (18.7% of the regions), whereas cluster 3 was weakly marked at the globular stage and gained H3K27me3 from the heart stage onwards (36.5% of the regions). Thus, H3K27me3 is dynamically regulated during embryogenesis: most dynamic regions exhibiting high enrichment during morphogenesis show reduced H3K27me3 levels by the mature green stage, whereas a smaller subset gains the mark. This highlights the transition to maturation as a major point of H3K27me3 remodelling. Representative loci illustrate how these changes relate to developmental programmes (Fig. 1E). Genes required during maturation lost H3K27me3 at the mature green stage. *DELAY OF GERMINATION1* (*DOG1*), a key regulator of seed dormancy (Bentsink et al., 2006), was strongly marked during morphogenesis but lost H3K27me3 at the mature green stage, when dormancy is established. Similarly, the 2S albumin seed storage protein gene *SESA3* lost H3K27me3 at the mature green stage, coinciding with storage protein accumulation (Guerche et al., 1990). Conversely, regulators of earlier embryonic phases gained H3K27me3 during maturation. *LEAFY COTYLEDON1* (*LEC1*), a master regulator of embryonic identity (Lotan et al., 1998) that must be repressed after germination (Bouyer et al., 2011; Yang et al., 2013), was weakly marked during morphogenesis but gained substantial H3K27me3 at the mature green stage. Likewise, *MEA*, which acts during early embryogenesis, became progressively marked, reaching its highest H3K27me3 levels at the mature green stage. Together, these results provide, to our knowledge, the first stage-resolved map of H3K27me3 in isolated *Arabidopsis* embryos, revealing extensive remodelling during the transition from morphogenesis to maturation. Genes controlling dormancy and storage reserve accumulation lose H3K27me3, whereas regulators of earlier embryonic phases gain it. Notably, PRC2-mediated repression of the embryonic programme has so far been considered a post-germination event (Bouyer et al., 2011; Yang et al., 2013). Our data indicate that H3K27me3 deposition at key embryonic regulators is already initiated during embryogenesis, possibly priming the embryo for the transition to seedling development.

### MEA is required for H3K27me3 at developmental regulators during embryonic morphogenesis

Embryos derived from *mea* egg cells display patterning defects and arrest before maturation (Grossniklaus et al., 1998; Simonini et al., 2021). Because *mea/mea* plants cannot be propagated without complementation, we used *mea/mea* plants carrying a dexamethasone (DEX)-inducible *pMEA::MEA-GR* transgene (Pires et al., 2016), grown without DEX. In the absence of DEX, more than 99% of seeds aborted, whereas DEX treatment restored seed development (Fig. 2A–C; Simonini et al., 2021). The few surviving seeds represent rare *mea* embryos that sporadically escape developmental arrest: these embryos reach the mature green stage, but are deformed and only rarely germinate (Fig. 2B). We profiled H3K27me3 in untreated *mea/mea pMEA::MEA-GR* embryos (hereafter *mea*) at the globular, heart, late heart and mature green stages to determine how the absence of MEA affects H3K27me3 during morphogenesis and whether these alterations persist or are compensated as embryos progress towards maturation (Table S3).

**Figure 2.**
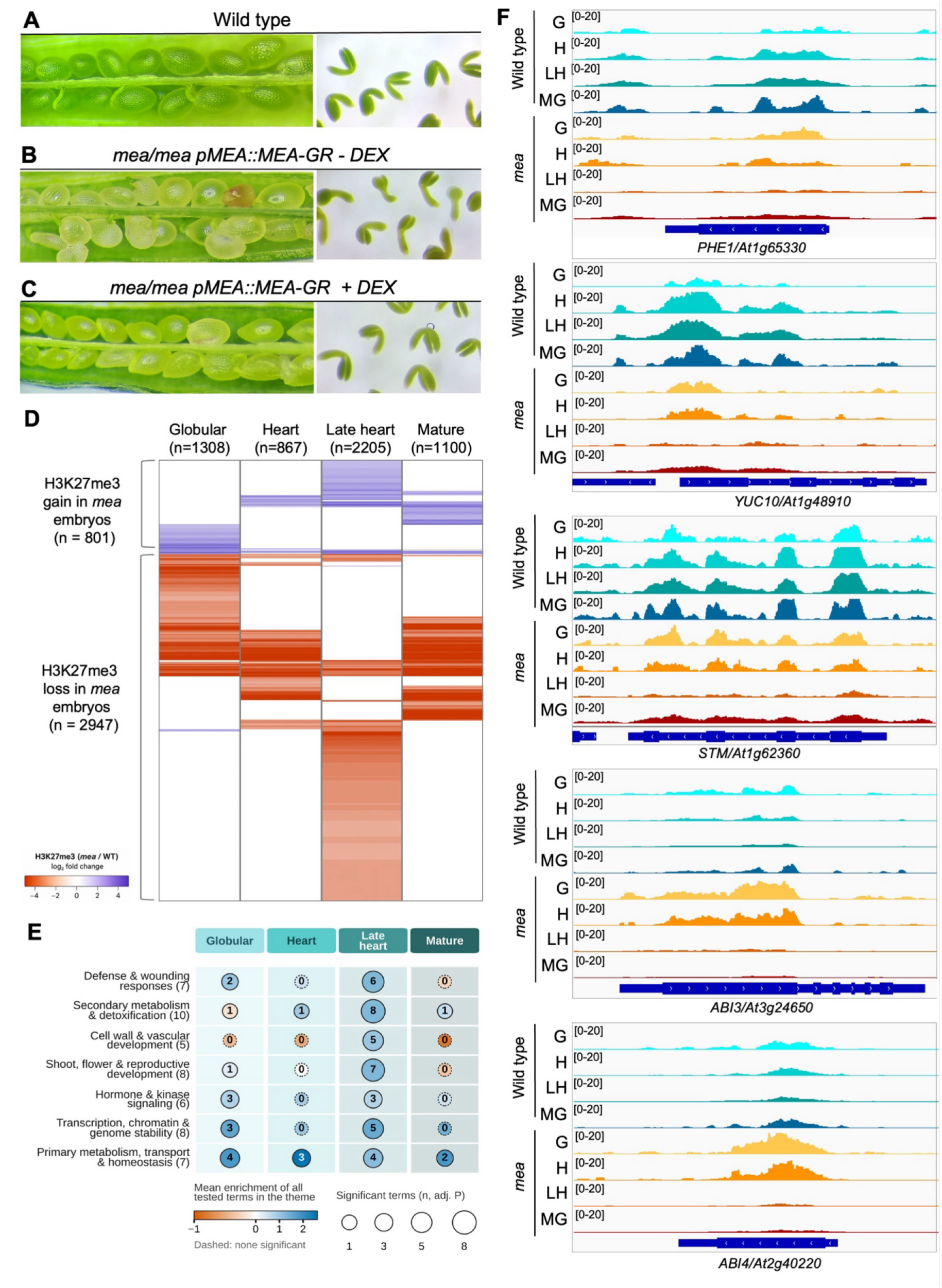
MEA establishes H3K27me3 at a defined set of loci throughout embryogenesis. **(A–C)** Siliques (left) and dissected embryos (right) of wild type (A) and *mea/mea pMEA::MEA-GR* without (B) and with (C) DEX. **(D)** H3K27me3 changes in *mea* relative to wild type at the four stages; each row is a differential region, coloured by log_2_ fold change; white, not differential at that stage. **(E)** GO themes of the associated genes. Legend as in Fig 1C. **(F)** H3K27me3 profiles at five loci in wild type (blue) and *mea* (orange) at globular (G), heart (H), late heart (LH) and mature green (MG). All tracks at the same scale (0–20).

Differential enrichment analysis identified 2,947 genomic regions with reduced H3K27me3 enrichment in *mea* embryos and 801 regions with increased enrichment, revealing a predominant requirement for MEA in H3K27me3 deposition (Fig. 2D; Table S3). Most changes were stage-specific: regions losing H3K27me3 formed distinct sets at the globular, heart and late-heart stages, with the largest set at the late heart stage, whereas regions gaining H3K27me3 were found mainly at the globular and late heart stages (Fig. 2D). Thus, the contribution of MEA to the embryonic H3K27me3 landscape is both locus- and stage-dependent. Genes associated with regions losing H3K27me3 were enriched for transcription and chromatin regulation, hormone signalling, development and primary metabolism (Fig. 2E). Defence and wounding responses were enriched at the globular and late heart stages, whereas cell wall and vascular development terms were predominantly represented at the late heart stage. These functional enrichments are consistent with the developmental defects previously described in *mea* embryos, which exhibit abnormal cell division, disrupted auxin distribution and signalling, and defects in embryonic patterning, particularly at the root pole (Simonini et al., 2021), but also a role for MEA in immunity towards pathogens (Roy et al., 2018). Our findings therefore provide a chromatin-level correlate of these phenotypes, suggesting that MEA-dependent H3K27me3 contributes to the regulation of developmental programmes necessary for proper embryonic patterning.

Inspection of individual loci illustrated these changes (Fig. 2F; Fig. S2). *PHERES1* (*PHE1*), *YUCCA10* (*YUC10*) and *CYCD1;1*, known targets of FIS-PRC2 (Köhler et al., 2003; Figueiredo et al., 2015; Simonini et al., 2021), showed reduced H3K27me3 enrichment in *mea* embryos. Similarly, *SHOOT MERISTEMLESS* (*STM*, Long et al., 1996), *PLETHORA*1 (*PLT1*, Aida et al., 2004) and *KNOTTED-LIKE FROM ARABIDOPSIS THALIANA1* (*KNAT1*, Lincoln et al., 1994), key regulators of shoot and root meristem identity and established PRC2 targets in vegetative tissues (Schubert et al., 2006), lost H3K27me3 in *mea* embryos, extending MEA-dependent regulation to developmental regulators of the embryonic body plan (Fig. 2F; Fig. S2). Conversely, the LAFL genes (*LEC1, LEC2, FUS3, ABI3* and *ABI4*), master regulators of seed maturation, provide a clear example of the regions that gain H3K27me3 in *mea*. They were strongly marked in *mea* globular and heart embryos, whereas in wild type H3K27me3 enrichment increased primarily at the mature green stage (Fig. 2F; Fig. S2). More generally, regions gaining H3K27me3 in *mea* embryos were enriched for loci that acquire the mark at maturation in wild type (cluster 3; Fig. 1D; Fig. 2F), suggesting that the absence of MEA leads to premature establishment of the maturation-associated H3K27me3 landscape. Since CLF and SWN are the two other PRC2 catalytic subunits which are also expressed during embryogenesis (Fig. 3A-C), this premature deposition may reflect their activity at maturation-associated targets in the absence of MEA. This suggests that MEA normally constrains the timing of H3K27me3 establishment at these loci.

**Figure 3.**
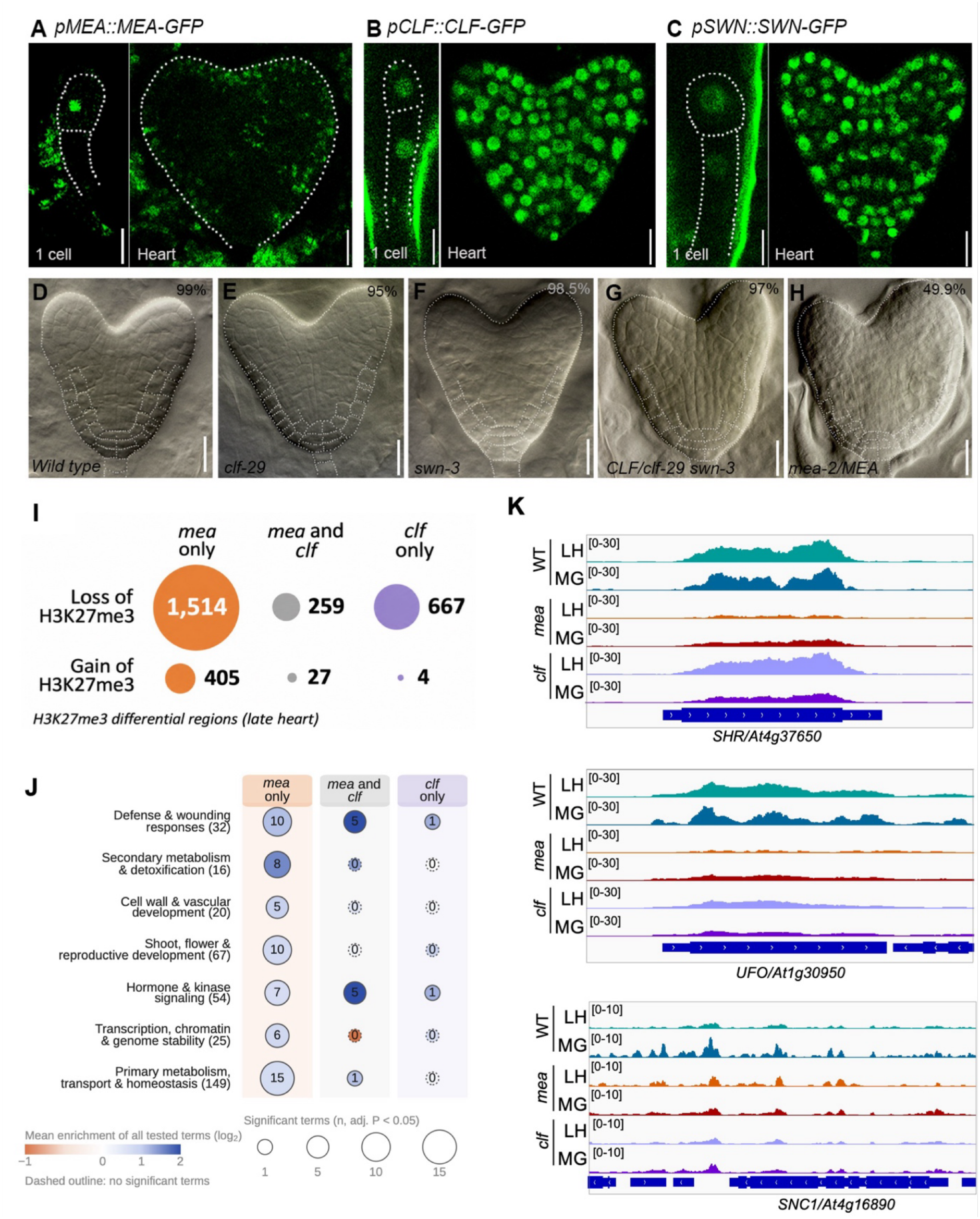
CLF and SWN are expressed in the embryo, but only MEA is required for H3K27me3 at developmental regulators. **(A–C)** Confocal images of *pMEA::MEA-GFP* (A), *pCLF::CLF-GFP* (B) and *pSWN::SWN-GFP* (C) in one-cell and heart-stage embryos. Dotted lines outline the embryo. **(D–H)** Cleared heart-stage embryos from wild type (D), *clf-29* (E), *swn-3* (F), *CLF/clf-29 swn-3* (G) and *mea-2/MEA* (H) plants. Embryos in (G) come from a segregating population in which one quarter is expected to be *clf-29 swn-3*. Percentages indicate the frequency of the phenotype shown. **(I)** Number of genes losing or gaining H3K27me3 in late-heart embryos of *mea* only, of both *mea* and *clf*, or of *clf* only, relative to wild type; bubble area is proportional to gene number. **(J)** GO themes enriched among genes losing H3K27me3 at late heart in each category. Legend as in Fig. 1C. **(K)** H3K27me3 tracks at a MEA-specific (*SHR*), a shared (*UFO*) and a CLF-specific (*SNC1*) locus in wild type (WT), *mea* and *clf* embryos at late-heart (LH) and mature-green (MG) stages; scale, normalized signal.

Notably, in *mea* embryos that reached the mature green stage, MEA-dependent loci retained only a small fraction of wild-type H3K27me3, which appeared more broadly distributed (Fig. 2F). This residual H3K27me3 may reflect a limited compensation by CLF or SWN, which is nevertheless insufficient to ensure normal embryogenesis, as these embryos arise at very low frequency and remain deformed. Together, these findings reveal that MEA plays a central role in shaping the embryonic H3K27me3 landscape, particularly at genes controlling developmental patterning, cell proliferation and hormonal responses. Importantly, the persistence of these chromatin defects throughout embryogenesis indicates that MEA activity during early development is critical for establishing an epigenetic landscape that cannot be fully restored by other PRC2 complexes at later stages.

### MEA, but not CLF, is required for H3K27me3 at regulators of the embryonic body plan

The persistent loss of H3K27me3 in *mea* embryos raises the question of why other PRC2 catalytic subunits cannot compensate for the absence of MEA. Interestingly, MEA-GFP accumulates at substantially lower levels and for a shorter period than CLF-GFP and SWN-GFP (Fig. 3A-C), despite MEA being the only catalytic subunit genetically required for normal embryogenesis (Fig. 3D-H; Grossniklaus et al., 1998). This suggests that the catalytic subunits have distinct contributions to the embryonic H3K27me3 landscape, despite their overlapping expression. To investigate this at the molecular level, we compared H3K27me3 profiles of *mea* and *clf* embryos at the late heart stage and mature green stages.

Loss of MEA affected H3K27me3 at a much larger number of genes than loss of CLF. At the late-heart stage, loss of MEA affected H3K27me3 at substantially larger number of genomic regions than loss of CLF: 1514 genes lost H3K27me3 only in *mea*, 667 only in *clf*, and 259 in both mutants (Fig. 3I; Table S4). Enrichment of H3K27me3 was rare in both mutants, and was almost exclusively associated with the loss of MEA (Fig. 3I). Genes losing H3K27me3 specifically in *mea* were enriched for terms across all functional themes, including shoot, flower and reproductive development, transcription and chromatin, hormone signalling, and cell wall and vascular development (Fig. 3J; Table S4). Among them were key regulators of the embryonic body plan, such as *STM, WUSCHEL* (*WUS*), *CUP-SHAPED COTYLEDON1* (*CUC1*), *KNAT6, SHORT-ROOT* (*SHR*), and *AINTEGUMENTA* (*ANT*), none of which showed reduced H3K27me3 in *clf* embryos (Fig. 3K; Table S4). In contrast, genes losing H3K27me3 in *clf*, either alone or together with *mea*, were predominantly enriched for defence and signalling terms, mainly reflecting clusters of disease-resistance and receptor-kinase genes such as *SNC1* (Fig. 3J,K). Notably, the few developmental regulators affected in both mutants were primarily associated with floral development (Fig. 3K), including *UNUSUAL FLORAL ORGANS* (*UFO*), *AGAMOUS* (*AG*) and *SEPALLATA3* (*SEP3*) consistent with the well-established role of CLF in repressing floral developmental programmes (Goodrich et al., 1997; Schubert et al., 2006). Thus, although CLF is abundant in the late-heart embryo, it cannot compensate for the absence of MEA at key developmental regulators. Because MEA is no longer detectable from the heart stage onwards (Fig. 3A), the loss of H3K27me3 at these loci in *mea* embryos likely reflects a failure to establish the mark during early embryogenesis, rather than a requirement for continuous MEA activity. The mature green comparison supports this. At the late heart stage, only a small fraction of the loci that lost H3K27me3 in *mea* also lost it in *clf* (242 of 1,665 genes, Table S4). At mature green, nearly half did (226 of 507; Table S4), while loci affected in *clf* alone became rare (51 genes, against 436 at late heart, Table S4). CLF therefore acts increasingly at MEA-dependent loci rather than at new targets of its own, although this comparison involves the rare *mea* embryos that escape arrest. This suggests that the establishment and maintenance of H3K27me3 at these targets may involve distinct PRC2 activities. The basis of this specificity remains to be determined. One possibility lies in the composition of the complex: MEA forms a distinct PRC2 with FIS2 (Wang et al., 2006), which interacts only weakly with CLF, potentially allowing MEA-containing complexes to access targets that CLF-containing complexes cannot. Alternatively, MEA may act during a restricted developmental window when the embryonic chromatin landscape is first established, after which these loci become less accessible to *de novo* H3K27me3 deposition. Together, our findings reveal that PRC2 catalytic subunits are not functionally interchangeable during embryogenesis and identify MEA as a key determinant of H3K27me3 establishment at regulators of the embryonic body plan. This provides a molecular basis for the unique genetic requirement for MEA during early plant development.

## MATERIAL and METHODS

### Plant growth

Seeds were sown on half-strength MS media (1/2 MS salt base [Carolina Biologicals, USA], 1% sucrose, 0.05%MES, 0.8% Phytoagar [Duchefa], pH>5.7 with KOH), stratified for 3-4 days at 4^°^C in the dark, and then moved to long-day conditions (8h dark at 18^°^C, 16h light at 22^°^C, 70% humidity). When showing four true leaves, seedlings were transplanted to soil and grown under long-day conditions in a walk-in growth chamber (8h dark, 16h light, 22^°^C, 70% humidity).

The following reporter lines and mutants were used in this study: *pCLF::CLF-GFP* and *pSWN::SWN-GFP* (Shu et al., 2019), *pMEA::MEA-GFP* (Simonini et al., 2021), *mea pMEA::MEA-GR* (Pires et al., 2016), *CLF*/*clf-29 swn-3* (Mozgová et al., 2017), *clf-2* (Goodrich et al., 1997), *mea-2/MEA* (Grossniklaus et al., 1998).

### Clearings and embryo morphological analysis

For imaging developing embryos, seeds were dissected from the siliques and directly mounted in Clearing solution (Chloral Hydrate:Water:Glycerol 8:2,5:1 w/v/w). Seeds were imaged after approximately 30–45 min, once sufficient clearing had occurred. Images were taken using a Zeiss DMR microscope equipped with DIC filters and a Leica Flexacam C3 LSR camera.

Schematic illustrations in Figure 1A were generated from original mPS-PI-stained embryo images, with backgrounds removed and colours adjusted using Adobe Photoshop.

### Confocal imaging

Confocal imaging of *pCLF::CLF-GFP, pSWN::SWN-GFP* and *pMEA::MEA-GFP* reporter lines was performed using a Leica TCS SP8 multiphoton microscope equipped with RLD detectors operating in photon-counting mode. Seeds were dissected from siliques and placed in a drop of water on a glass slide. Embryos were released from the seeds by gently applying pressure with a coverslip and using dissecting needles. Single optical sections through the embryos were acquired.

### CUT&Tag

CUT&Tag was performed according to the protocol described by Fu et al. (2026). *Arabidopsis* embryos were collected using an approach based on the embryo isolation procedures described by Raissig et al. (2013) and Simonini et al. (2021), with the following adaptations. Custom-manufactured capillaries (BioMedical Instruments) were used for embryo collection with a micromanipulator, and capillary diameter was adjusted according to embryo developmental stage to facilitate stage-specific collection and minimise contamination between developmental stages. Capillaries with diameters of 30 µm, 50 µm, and 70 µm were used for globular (G), heart (H), and late-heart (LH) stage embryos, respectively. Mature green (MG) embryos were collected using a stereomicroscope and a P1000 pipette, without requiring a micromanipulator, owing to their larger size. Embryos were collected in rounds of approximately 300, and rounds were accumulated into two independent pools for the globular stage and three for all other stages, each pool deriving from a separate set of collections and plant batches and processed as a biological replicate. In total, approximately 13,000 globular, 7,000 heart, 5,000 late-heart and 1,000 MG embryos were collected, corresponding to approximately 6,500, 2,300, 1,700 and 330 embryos per replicate, respectively. The libraries at globular stage were sequenced on two independent runs. Reads from the same library were merged before analysis, giving two biological replicates at the globular stage and three at all other stages. Correlations between runs of the same library (Fig. S1) were used to confirm technical reproducibility. The primary antibody used was rabbit anti-H3K27me3 (#9733; Cell Signaling Technology; 1:50 dilution). Secondary antibodies were anti-mouse (ab46540; Abcam; 1:50 dilution) and anti-rabbit (ABIN101961; Antibodies-online; 1:50 dilution). Generated libraries were pooled and sequenced using an Illumina NovaSeq X Plus sequencer. The genotype used are Wild type, *mea pMEA::MEA-GR and clf-2*.

### Bioinformatic analysis

Following removal of sequencing adapters and low-quality bases with fastp (version 0.23.4 with the options -l 30 --detect_adapter_for_pe; Chen et al., 2018) paired-end reads were aligned to the *Arabidopsis thaliana* reference genome (TAIR10) using bowtie2 (version 2.5.3 with the options --local --very-sensitive --no-mixed --no-unal --no-discordant --phred33 -I 10 -X 700; Langmead and Salzberg, 2012). Only reads with a minimal alignment quality of 10 were kept. Duplicates were marked with Picard tools (version 2.18.25, broadinstitute.github.io/picard). Peak calling was done with MACS2 (version 2.2.7.1 with the options -f BAMPE -g 119146348 --nomodel -q 0.05 --broad --broad-cutoff 0.1; Zhang et al., 2008). Peaks from all samples were merged with multovl, keeping only peaks with at least two overlaps (version 1.3 with the option -m 2 -u; Aszódi, 2012). We used the term “regions” for these merged peak sets - Reads per region were counted with feature Counts (version 2.0.6 with the options -O -p; Liao et al., 2014). Regions were intersected with the *Arabidopsis thaliana* gene annotation (Araport11) using 3/1.5 kb up-/down-stream flanking sequences and the program mapGenomicRangesOverlap (github.com/MWSchmid/mapGenomicRanges). When we associated regions with genes, we used any overlap within the gene-body and the flanking sequences.

For differential binding, variation in counts per regions was analyzed with a general linear model in R with the package DESeq2 (version 1.38.3; Love et al., 2014) according to a factorial design with all explanatory factors combined into a single factor (Schmid, 2017). Specific conditions were compared with linear contrasts. Within each comparison, P-values were adjusted for multiple testing (Benjamini-Hochberg). Regions with an adjusted P-value (false discovery rate, FDR) below a certain threshold and a minimal log_2_ fold-change (i.e. the difference between the log_2_ transformed, normalized sequence counts, LFC) above a certain threshold were considered to be differentially bound. Normalized sequence counts were calculated accordingly with DESeq2 and log_2_(x+1) transformed.

For the overview of the H3K27me3 patterns in the wild type, all tissues/stages were compared to each other and the significance threshold was set to FDR < 0.05. Given the pairwise comparisons, we extracted regions that showed significantly higher signal in embryos compared to endosperm and seed (embryo-specific), in endosperm compared to embryo and seed (endosperm-specific), and in both embryo and endosperm compared to seed (embryo and endosperm-specific). No seed-specific region was found. To generate the clusters that show the H3K27me3 dynamics in the wild-type embryo, we used all regions with FDR < 0.01 and a minimal absolute LFC of 2 in any of the pairwise comparisons between embryo samples. Signals (normalized and log_2_(x+1)-transformed sequence counts) were averaged per stage, scaled (Z-scores) and clustered into four groups using the R package Mfuzz (version 2.58.0; Kumar and Futschik, 2007).

For detecting changes in H3K27me3 occupancy in the *mea* and *clf* mutants: Mutant and wild type were compared for each embryonic stage and regions with FDR < 0.05 and abs(LFC) ≥ 2 were identified as significant. The *mea* and *clf* mutants were compared directly using the LFCs obtained in the comparisons.

For functional characterization (Gene Ontology): To functionally characterize gene sets, we tested for enrichment of gene ontology (GO) terms using topGO (version 2.50; Alexa et al., 2006) in conjunction with the GO annotation available through biomaRt (Durinck et al., 2009). Analysis was based on gene counts using the ‘weight’ algorithm with Fisher’s exact test (both implemented in topGO). A term was identified as significant if the P-value was below 0.05 (except for the *mea*/*clf* versus wild-type comparisons with the CUT&Tag data, for which we used a threshold of 0.01).

## Acknowledgements

We thank Yuhai Cai (Agriculture and Agri-Food Canada) for sharing the *CLF-GFP* and *SWN-GFP* reporter lines, and Iva Mozgová (Institute of Plant Molecular Biology, Biology Centre of the Czech Academy of Sciences, Czech Republic) for providing the *CLF/clf-29 swn-3* mutant line. We thank the Functional Genomics Center Zurich (FGCZ) for sequencing services and technical assistance, and Ueli Grossniklaus (University of Zurich) for providing access to equipment. We are grateful to Christof Eichenberger, Arturo Bolaños and Agnesa Lleshaj-Pitaqi (University of Zurich) for general laboratory support, and to the members of the Molecular Embryology laboratory for helpful discussions.

We acknowledge the use of ChatGPT (OpenAI) for language editing and grammatical corrections, as well as assistance with the graphical presentation of Gene Ontology (GO) enrichment results.

## Data availability

Short reads generated in this study were deposited at NCBI Sequence Read Archive (SRA, www.ncbi.nlm.nih.gov/sra) and are accessible through the accession number PRJNA1566944. Previously published endosperm (CUT&Tag) data were obtained from ENA (PRJNA1083574 from Del-Toro-De León et al., 2024).

## Author contributions

MS performed all CUT&Tag experiments and contributed to embryo collection. IDS contributed to bioinformatic analyses and embryo collection. DZ contributed to embryo collection. SS contributed to embryo collection and performed microscopy and embryo clearing analyses. MWS performed the bioinformatic analyses. MS and SS wrote the manuscript with input from all authors. SS secured funding and supervised the project.

## SUPPLEMENTARY MATERIAL

**Figure S1. Correlation analysis of H3K27me3 CUT&Tag datasets**. Heatmap of pairwise Pearson correlation coefficients calculated from normalized H3K27me3 enrichment profiles. Samples are grouped by hierarchical clustering, with dendrograms indicating their similarity; the colour scale indicates the Pearson correlation coefficient. Correlations are shown per sequencing run, so libraries sequenced on two runs appear twice; reads from the same library were merged before all downstream analyses, and the high correlation between runs of the same library confirms technical reproducibility. Sample names denote genotype and stage: embG, globular; embH, heart; embLH, late heart; embMat, mature green. *wt_endo* and *wt_seeds* are the previously published endosperm (Del Toro-De León et al., 2024) and whole-seed (Scotton et al., 2026) datasets, reanalysed here with the same pipeline.

**Figure S2. Additional examples of altered H3K27me3 enrichment in *mea* embryos**. Genome-browser profiles of H3K27me3 enrichment at *CYCD1;1, PLT1, KNAT1, LEC1, LEC2* and *FUS3* in wild-type and *mea* embryos at the globular (G), heart (H), late-heart (LH) and mature-green (MG) stages.

**Table S1. Tissue-specific and shared H3K27me3 occupancy in *Arabidopsis* embryos and endosperm**. This file contains the list of embryo-specific, endosperm-specific and shared H3K27me3-marked genomic regions, including genomic coordinates, gene annotations and average H3K27me3 signal across the analysed developmental stages and tissues.

**Table S2. Clustering of dynamic H3K27me3 profiles during *Arabidopsis* embryogenesis**. Genomic regions assigned to the four clusters shown in Fig. 1D, including cluster membership, genomic coordinates, associated gene annotations and average H3K27me3 signal across the four embryonic stages, endosperm and whole seeds.

**Table S3. Differential H3K27me3 occupancy in *mea* embryos compared with wild type across embryogenesis**. Differential enrichment analysis at the globular, heart, late-heart and mature-green stages, including genomic coordinates, log_2_ fold changes, raw and adjusted P values, and associated gene annotations. The overview worksheet summarises the numbers of regions gaining or losing H3K27me3 at different statistical thresholds.

**Table S4. Comparison of differential H3K27me3 occupancy in *mea* and *clf* embryos**. Genomic regions gaining or losing H3K27me3 in *mea* and/or *clf* relative to wild type at the late-heart and mature-green stages. Regions are classified according to mutant-specific or shared changes in H3K27me3 enrichment. Log_2_ fold changes, adjusted P values, genomic coordinates and associated gene annotations are provided.

